# Cortical Organization of Evoked Behavior Reflects Intrinsic Network Architecture

**DOI:** 10.64898/2026.12.22.776261

**Authors:** Jonah A. Padawer-Curry, Nischal Khanal, Timothy O. Laumann, Adam Q. Bauer, Abraham Z. Snyder

## Abstract

Coordinated movements can be evoked from cortical regions beyond classical motor cortex, but how this distributed motor topography relates to intrinsic functional organization remains unclear. We hypothesized that the cortical organization of coordinated motor output would correspond to resting-state networks (RSNs) expressed in spontaneous brain activity. We compared pan-hemispheric maps of optogenetically evoked multi-limb movements in awake Thy1-ChR2 mice with RSNs derived from spontaneous cortical calcium activity in a separate cohort of awake Thy1-jRGECO1a mice. Unsupervised classification of three-dimensional limb kinematics identified coordinated, ethologically interpretable responses, including eating-like movements, slow gait, and running. These responses occupied spatially organized cortical territories. The behavioral and RSN clustering hierarchies shared a broad separation of somatomotor from other cortical territories but differed in their finer subdivisions. Boundary orientations were preferentially aligned across RSN and behavioral maps, and alignment was strongest where both maps exhibited prominent boundaries. Strong correspondence extended across orofacial motor, limb somatosensory, retrosplenial, and parietal regions. However, narrow bands of cortex encompassing central motor and barrel cortex/posterior secondary motor cortex showed limited agreement. Regional mismatches could reflect unmeasured movements, finer behavioral subdivisions within broad RSNs, or differences in the descending motor pathways recruited by stimulation. These findings suggest that intrinsic network architecture is reflected in the distributed cortical organization of coordinated motor output.

## INTRODUCTION

Understanding how behavior is represented in the brain is a central objective of cognitive neuroscience. The study of localized brain function (“functional mapping”) dates back more than a century to Broca’s description of patients with expressive aphasia following left frontal lesions^1^. The motor and sensory effects of direct cortical stimulation were systematically mapped in Penfield’s pioneering studies using electrical stimulation of the cortical surface in patients undergoing craniotomy^2^. Since then, electrical stimulation studies in humans have yielded remarkable observations regarding how activating discrete brain regions can elicit vocalization, somatosensation, visual hallucinations, memory-like experiences, and emotions or other affective responses^3–7^. Similar electrical stimulation experiments can also be performed in animals^8–10^, although communication barriers preclude direct assessment of their subjective experiences. Instead, behavioral and psychophysical analyses can be used to infer the perceptual and behavioral consequences of stimulation^11,12^. An important limitation of conventional stimulation mapping using electrical stimulation, however, is that the entire brain cannot readily be sampled in a single experiment, necessitating the compilation of results across multiple studies to construct comprehensive maps of brain function. In mice, recent advances in optogenetics have made it possible to stimulate discrete brain regions using light in genetically modified animals; this approach, termed light-based motor mapping^13–15^ (LBMM), enables systematic stimulation across the cortical surface under consistent experimental conditions. As a result, LBMM facilitates comprehensive mapping of motor representations and coordinated actions^16^.

Together, electrical stimulation and LBMM studies described above have established essential details of the topographical organization of motor movement representation in the rodent cortex. However, these approaches typically conceptualize the cortex as a collection of localized functional territories, without accounting for the broader functional networks within which these representations are embedded. Yet increasing evidence suggests that the effects of regional electrical or optical interrogation are shaped by the broader network connectivity structure of that region. In humans, intrinsic network membership predicts the type and frequency of stimulation-elicited effects^3^. In mice, stimulation paradigms have demonstrated that complex movements depend on intracortical synaptic transmission^17^, optogenetic- and sensory-evoked activity propagates between somatosensory and motor cortex^18–21^, and reciprocal thalamocortical interactions support motor preparation^22^. Despite these findings, it remains unclear whether cortical territories that generate distinct behaviors are organized according to the functional networks expressed in spontaneous brain activity.

Advances in preclinical functional neuroimaging approaches, specifically, wide-field optical imaging (WOI) and resting-state functional magnetic resonance imaging (rs-fMRI), have revealed that the rodent brain, like the human brain, is organized into spatially distributed, intrinsically connected, functional networks^23–26^. These resting-state networks (RSNs) provide a framework for understanding how anatomically distinct brain regions might interact to support coordinated brain activity and behavior. RSN mapping reveals the functional architecture of the brain but does not directly establish the functional significance of individual networks. In humans, comparison of RSN topography with task-based fMRI responses has helped establish functional associations with these networks^27^. This mode of inference depends on a priori-defined psychological constructs^28^. Experiments employing “precision” methodology, *i.e.*, extended fMRI data acquisitions in individual humans, have further demonstrated that functionally distinct subdivisions of RSNs can be associated with related but separable cognitive operations^29–31^.

The rapidly growing body of literature documenting covariation between spontaneous large-scale brain activity and behavioral and physiological observables, including whisking and locomotion ^32–36^, pupil-linked arousal^32–34,37,38^, and peripheral physiology^37,39–42^, further links large-scale neural dynamics to behavior. However, it is unknown whether motor representations identified through stimulation are preferentially associated with specific RSNs, distributed across multiple networks, or systematically organized in relation to intrinsic functional network boundaries. Establishing this correspondence will help integrate stimulation-based maps of causal motor function with network-level descriptions of brain organization.

In this study, we investigated the correspondence between motor representations and intrinsic functional architecture in mice. We hypothesized that cortical clusters of stimulation-evoked behaviors would exhibit a similar spatial organization to RSNs, as reflected by the alignment of their boundaries. Comparing boundaries tests whether spatial transitions in intrinsic functional organization coincide with changes in stimulation-evoked behavior, without requiring one-to-one correspondence between whole networks and behavioral representations. To test our hypothesis, we analyzed multi-limb motor responses elicited by cortical-wide optogenetic photostimulation in awake Thy1-ChR2 mice^16^. Stimulation evoked region-specific coordinated movements involving all four limbs depending on the regions targeted. Unsupervised machine classification of the motor responses identified distinct behavioral categories with ethologically relevant behaviors, including eating and running. Behaviors were organized into distinct, spatially contiguous cortical territories. Comparison of these clusters to RSNs derived from wide-field imaging of excitatory calcium activity in awake Thy1-jRGECO1a mice^26^ revealed substantial but incomplete boundary alignment. These findings suggest that intrinsic functional architecture and stimulation-defined motor representations reflect shared principles of cortical organization and provide a framework for investigating how distributed brain networks contribute to coordinated behavior.

## RESULTS

### Multi-modal mapping of cortical function

We compared the cortical organization of optogenetically evoked multi-limb responses with resting-state networks (RSNs) using two independently acquired datasets. From the first dataset from our group^16^, Thy1-ChR2 mice underwent pan-hemispheric optogenetic stimulation (**Fig. 1a**), and stimulation-evoked limb movements were tracked in three dimensions using DeepLabCut^43^. Individual limb motor maps overlapped extensively, indicating co-recruitment of multiple limbs (**Fig. 1b**). Stimulation within these overlapping territories elicited complex, coordinated multi-limb movements (**Fig. 1c**). The second dataset from our group^26^ comprised wide-field optical imaging (WOI) of calcium dynamics in a separate cohort of awake Thy1-jRGECO1a mice under task-free (“resting-state”) conditions (**Fig. 1d**). Resting-state functional connectivity (RSFC) was used to identify RSNs (**Fig. 1e**). Together, these datasets enabled comparison of stimulation-defined motor representations with intrinsic functional organization.

**Fig. 1.**
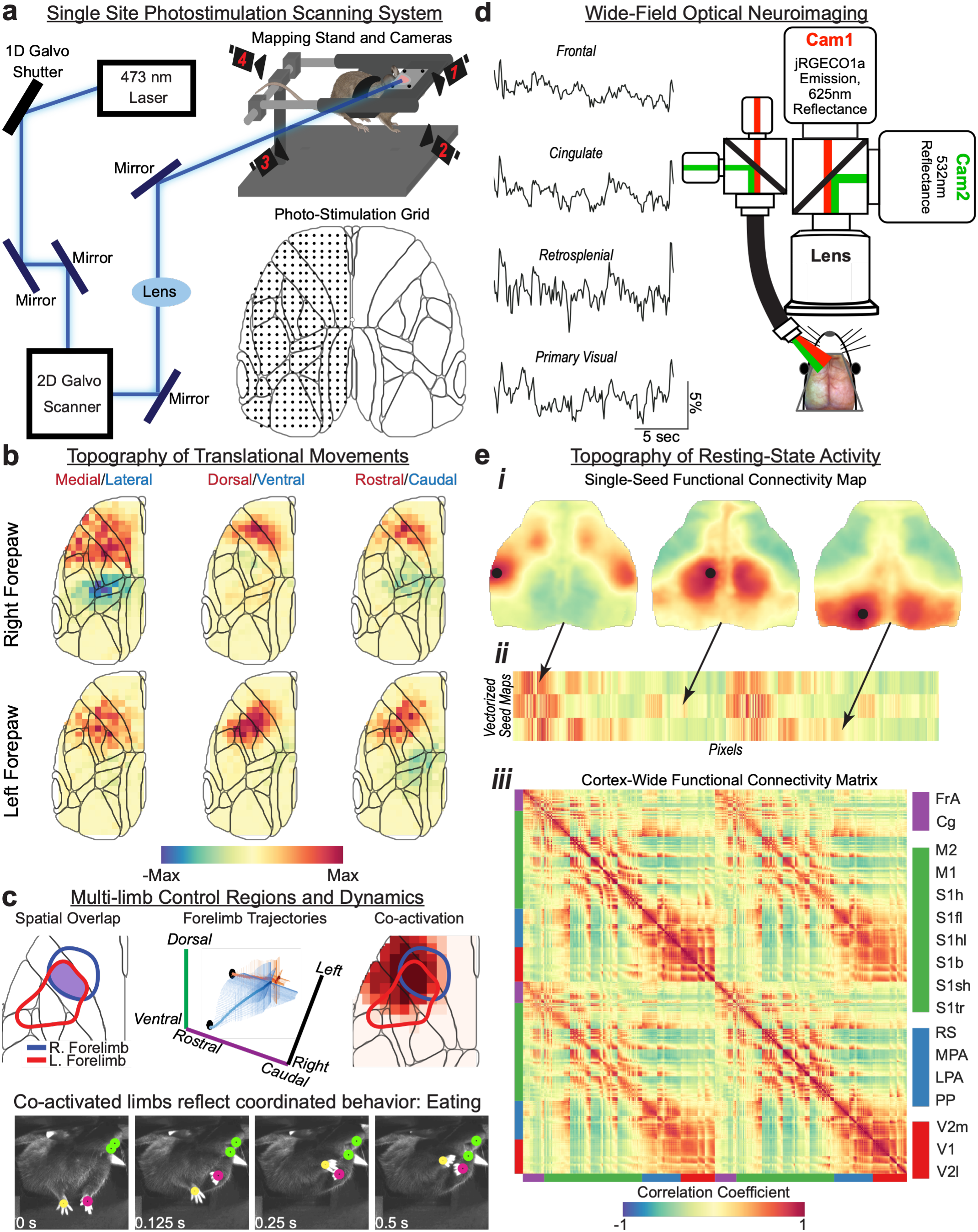
Multi-limb optogenetic motor mapping and wide-field optical imaging provide independent views of cortical organization in separate cohorts of mice. Multi-limb optogenetic motor mapping extends traditional optogenetic motor mapping techniques by enabling concurrent assessment of three-dimensional, coordinated movements of multiple limbs. This approach allows for the analysis of complex, ethologically interpretable behaviors. **a) Whole-hemisphere cortical optogenetic stimulation.** Data displayed are previously published from our group^16^. A 473-nm laser was used for cortical stimulation, which was optically shuttered with a 1D galvanometer and delivered to the cortex through a series of mirrors. A 2D galvanometer guided the laser across the left hemisphere. The photostimulus consisted of 2.5-second blocks, with a 500 ms stimulation train (10 ms pulses at 50 Hz). A grid of 378 sites, spaced approximately 300 µm apart, was projected over the entire left hemisphere. Stimulation was conducted in a manner that avoided sequential activation of neighboring sites. Four cameras were positioned to capture the front and back limbs and features of the mouse (*e.g*., right forepaw and left hindpaw) which were tracked using DeepLabCut^43^. **b) Topographical analysis of limb movements.** For each stimulation site, time traces of each direction and limb were summed over the intra-stimulus period to quantify the extent of feature movement/translation. This process yielded a topographical map of limb and directional movement, allowing for the assessment of cortical topography related to complex (*e.g*., directional) motor control of specific features/limbs. The analysis revealed that different cortical areas are responsible for varying directions, magnitudes, and limbs. Notably, distinct rostral and caudal portions of the motor maps were often observed, each with specific functions, such as moving the limb forward or medially/laterally. This phenomenon suggests that more nuanced topographies are required for more complex movements. **c) Sites controlling multiple limbs give rise to coordinated, ethologically interpretable, behaviors.** The topography of many maps revealed a significant degree of overlap, indicating that stimulation of certain sites elicited movement in multiple limbs. For example, the motor maps for the left and right forepaws overlapped (top, left), resulting in a coordinated reaching-like movement (top, middle). When this overlap was assessed in conjunction with the mouth topography (top, right), and upon visually analyzing the associated video (bottom), it is evident that these overlapping sites elicit complex, coordinated movements across limbs, often reflecting behaviors that are ethologically interpretable (*e.g.*, eating). This phenomenon challenges the widely accepted notion that cortical topography reflects the control of individual limbs and instead suggests an organization based on function. **d) Wide-field optical imaging (WOI) of resting-state calcium dynamics.** A second, previously published dataset was used to map resting-state networks ^26^. Spontaneous neuronal activity was recorded with WOI in awake Thy1-jRGECO1a mice. Two cameras simultaneously collected jRGECO1a fluorescence emission (625 nm; CMOS2) and 532-nm reflectance (CMOS1). Representative fluorescence time courses from frontal, cingulate, retrosplenial, and primary visual cortex show spontaneous fluctuations. **e) Topography of resting-state networks.** Data were filtered to the infraslow activity band (ISA; 0.01–0.08 Hz), and resting-state functional connectivity (RSFC) was computed between all pixel pairs. (i) Example single-seed functional connectivity maps, with seed locations marked by black dots. (ii) Each seed map was vectorized to form one row of the cortex-wide functional connectivity matrix (iii). That matrix was averaged across mice, and its pixels were ordered by Allen atlas parcels (*e.g*., FrA, Cg, M2, M1, S1, RS, V1).

### Stimulation-evoked behaviors are topographically organized across cortex

Previously published results from our group^16^ demonstrated a topography of directional limb movements, such as focal dorsal/ventral movements of the left and right forepaws (**Fig. 1b**). Individual limb representations overlapped extensively, with stimulation at a single site recruiting coordinated movements of multiple limbs (**Fig. 1c, top**). These coordinated responses included eating-like movements, in which the forepaws moved toward the mouth as it opened (**Fig. 1c, bottom)**. We therefore examined whether distinct patterns of coordinated movement formed identifiable cortical networks.

We applied unsupervised classification to characterize stimulation-evoked multi-limb responses and map their cortical topography. Here, we use “behavior” to describe a coordinated pattern of stimulation-evoked movement, without implying a particular intention, goal, or subjective experience. Pairwise limb kinematic features (*e.g.*, speed and acceleration) were analyzed using nonlinear dimensionality reduction and hierarchical clustering to identify behavioral clusters without predefined labels. Clusters were therefore defined by movement kinematics rather than an observer’s interpretation of their purpose. Ethological labels were assigned afterward to describe their resemblance to familiar actions. Unsupervised classification identified slow-gait-like movements, characterized by sequential forward stepping of the limbs (**Fig. S2b**), recovered the previously described eating-like response as a distinct behavioral cluster^16^.

Mapping cluster assignments onto the cortical surface revealed spatially contiguous territories despite the absence of geometric constraints in the clustering procedure (**Fig. 2a**). Eating-like and grabbing-like responses were elicited within Allen atlas-defined somatomotor cortex, whereas running-like and walking-like responses extended into parietal and retrosplenial regions. A separate cluster characterized by no tracked motor output occupied most of visual cortex. Together, these findings demonstrate that distinct stimulation-evoked multi-limb responses are topographically organized across much of the dorsal cortex in awake mice.

**Fig. 2.**
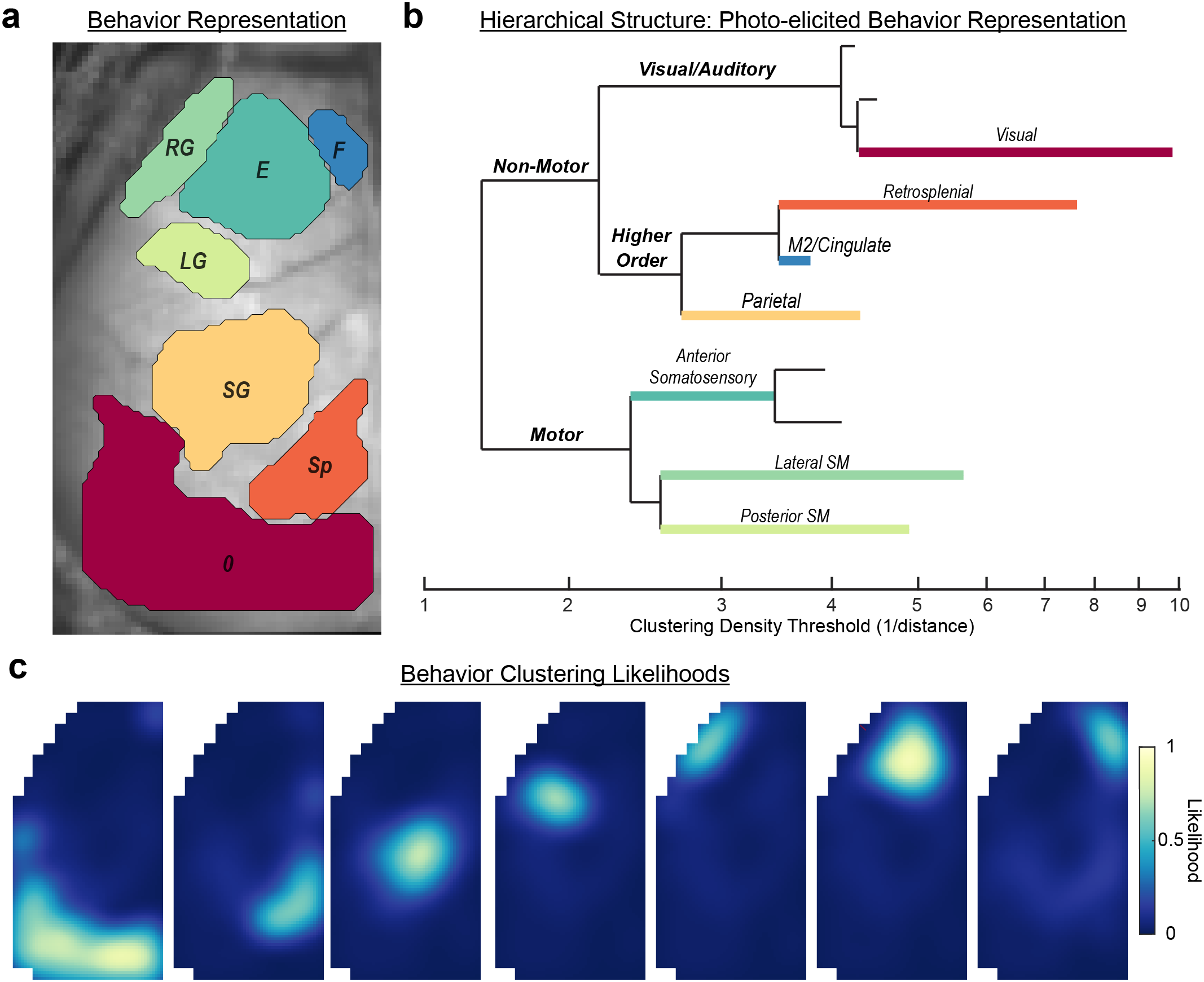
Hierarchical organization of behavior. Clustering topography and hierarchical structure of the behavior data (clustered via HDBSCAN) was visualized. **a) Behaviors are topographically organized on the cortex.** Each stimulation site was assigned a cluster identification/label, represented by color, corresponding to the multi-limb dynamics shown in Fig. S2. Cluster names (*e.g*., Sp: Sprinting) are overlaid on the clusters. No a priori geometric constraints were applied in the clustering algorithm; however, cluster assignments were contiguous and spatially adjacent on the cortical surface. Within the Allen-defined motor cortex clusters associated with a right-forelimb grab and eating behavior were identified. Notably, the left-grab cluster did not entirely fall within the motor cortex and slightly overlapped with anterior parts of Allen-defined somatosensory regions. Right and left grabs (RG and LG, respectively) were located lateral and posterior from one another, with the eating cluster wedged between and medial to these clusters, reflecting the engagement of both forelimbs. A cluster corresponding to Allen’s M2/cingulate (part of the anterior default mode network); Foraging, (F) was also identified, located medial to the SM clusters. Outside the canonically defined somatomotor cortex, a cluster reflecting slow gait was identified over the parietal, posterior somatosensory, and lateral retrosplenial networks, bordering a cluster predominantly within retrosplenial regions and was associated with sprinting behavior. Lastly, a large cluster overlapping with visual networks revealed a region that did not elicit any movements. **b) Hierarchical structure of photo-elicited behavior.** Hierarchical clustering trees were computed and visualized using HDBSCAN. The final clusters deemed optimal by HDBSCAN are color-coded to correspond with the clusters in panel a. At the highest level of the hierarchy, there is a division between motor and non-motor regions. The motor region further divides into the anterior SM region (E) and other motor regions, which eventually separate into the lateral (RG) and posterior (LG) SM regions. In the non-motor branch, the hierarchy splits into the visual network and regions responsible for higher-order functions. Within this higher-order cluster, the parietal region (SG) diverges from a branch combining the M2/cingulate (F) and retrosplenial (Sp) regions. Notably, the cingulate and retrosplenial regions are grouped together, regions that are typically considered constellations of the default mode network. **c) HDBSCAN likelihood maps.** For each cluster assignment, HDBSCAN outputs a likelihood map of each pixel belonging to that cluster. The spatial gradients are computed (and required for the calculation of vector boundariness) and the likelihood maps and corresponding gradient fields are overlaid.

### RSFC and stimulation-evoked behaviors exhibit similar hierarchal organization

#### Hierarchical organization and spatial gradients of RSFC

Resting-state calcium signals from awake Thy1-jRGECO1a mice (**Fig. 1d**) were filtered between 0.01-0.08 Hz (infraslow activity, or ISA, band). Pixel-pair correlations were computed (**Fig. 1e**) and hierarchically clustered using Ward’s method (**Fig. 3a**), which, like the behavior clustering algorithm, preserves the hierarchical structure (**Fig. 2b**, **Fig. 3b**). This approach preserves multiscale relationships between regions and enables direct comparison with hierarchically clustered behavioral data. To visualize the RSFC parcellation, we selected a dendrogram cut yielding a level of subdivision comparable to prior data-driven cortical parcellations^24,44–46^. Cluster identities were assigned based on proximity to regions defined in the Allen Mouse Brain Atlas^47^.

**Fig. 3.**
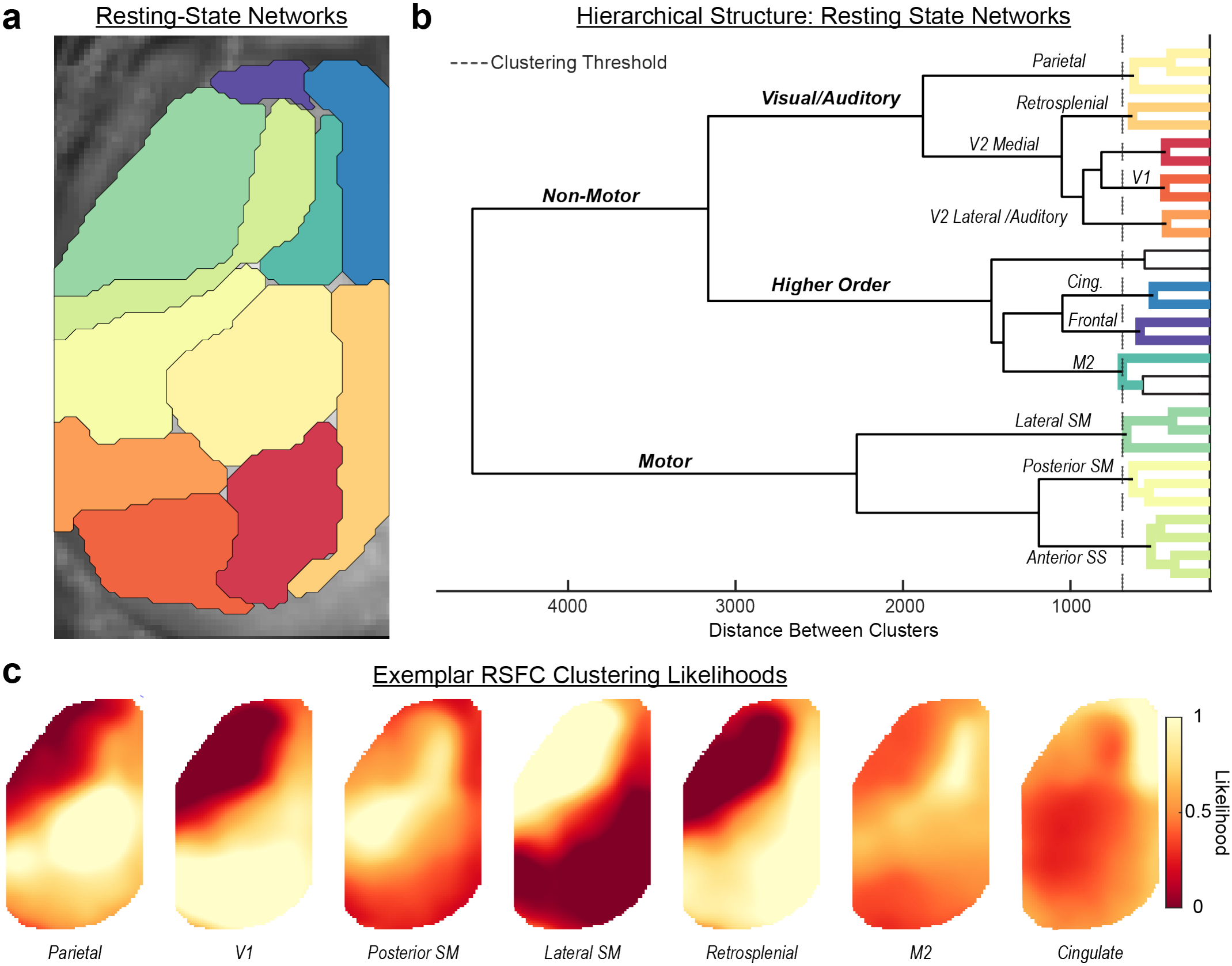
Hierarchical organization of function. Resting-state data from a different cohort of mice (Thy1-jRGECO1a, *n* = 6) was filtered to capture frequencies between 0.01-0.08 Hz (ISA band), and pixel-pair correlations were computed to assess the functional connectome. This RSFC matrix was clustered using Ward’s method, which like HDBSCAN, respects the functional hierarchy. A clustering threshold for the RSFC was chosen to closely match existing reports of data-driven functional topography. **a) Clustering of RSFC.** Group-averaged RSFC matrices were computed and clustered using Ward’s method, which respects the intrinsic hierarchy of the data. A clustering threshold was chosen to ensure that the number of clusters matched those reported in previous studies and the Allen atlas. The most medial clusters overlapped with Allen-defined cingulate and retrosplenial networks. Additionally, there was significant correspondence between Allen-defined visual and parietal regions and their data-driven analogs. However, the somatomotor regions showed significant differences from the Allen-defined regions. A region primarily within the Allen somatosensory area was present; however, anterior to this, yet still falling partially within the somatosensory area, there were regions that extended far into both Allen’s M1 and M2. Lastly, a region medial to both the Allen and data-driven cingulate region was identified, which we have named M2/cingulate, along with a frontal region that was positioned posterior to the Allen-defined region. Overall, SM regions extended beyond the behavior SM clusters, which were much more constricted to motor regions. **b) Resting-state functional hierarchy.** Data-driven clusters were named based on their closest correspondence to Allen-defined regions. The hierarchical organization of resting-state data was assessed using Ward’s algorithm. At the highest level of the hierarchy, there is a division between motor and non-motor regions, a phenomenon also observed in the behavioral hierarchy. Motor regions are further divided into an anterior region (anterior SM) and posterior regions, which then split into a posterior region (posterior SM), predominantly within the somatosensory area, and an anterior region that intersects with somatosensory, M1, and M2 regions. Non-motor regions split into areas typically associated with higher-order functions (cingulate, frontal, and secondary motor) and visual/auditory regions, which include parietal, visual, and retrosplenial areas. Notably, parietal and retrosplenial regions were grouped together but were not clustered with the cingulate region as they were in the behavioral clustering. **c) RSFC likelihood maps.** Likelihood maps for resting-state functional connectivity (RSFC) were generated. Initially, a similarity matrix was constructed by calculating the spatial correlation between all pairs of seed-based functional connectivity (FC) maps. For each region defined by Ward’s clustering, the similarity maps of all pixels within the cluster were averaged and normalized on a scale from 0 to 1, producing a likelihood map representing the probability of each pixel belonging to that cluster. Additionally, spatial gradients of these likelihood maps were computed and overlaid.

Hierarchical clustering of RSFC revealed a multiscale cortical organization. At the coarsest level, the cortex segregated into motor and non-motor branches (**Fig. 3b**), consistent with prior workl^25^. Motor regions further bifurcated into lateral somatomotor (SM) areas and posterior SM/anterior somatosensory (SS) regions, which subsequently split at finer hierarchical levels. Non-motor regions initially bifurcated into a parietal branch and a branch comprising other posterior regions. These posterior regions then separated into retrosplenial and auditory/visual clusters, which ultimately subdivided into V1, V2, and auditory areas in line with previous reports^25^.

To examine the spatial transitions in functional connectivity, we computed spatial gradients of all RSFC seed maps derived from our data-driven parcellation (**Fig. 3c; Fig. S3**). Consistent with prior reports^25^, we observed strong gradient magnitudes (*i.e.*, large spatial changes in RSFC values) surrounding the parietal cortex, indicating pronounced spatial changes in connectivity (**Fig. S3b**). Additionally, a prominent anteromedial gradient was present across nearly all gradient maps.

#### Correspondence between RSFC and behavioral hierarchies

We compared the hierarchical organization of RSFC with that of stimulation-evoked behavioral responses (**Figs. 2b and 3b**). The two hierarchies were derived from different features and clustering procedures. RSFC clustering grouped cortical locations by their correlation profiles using Ward’s method, whereas behavioral clustering grouped stimulation sites by their evoked multi-limb kinematics following nonlinear dimensionality reduction. We therefore examined whether broad divisions and nested subdivisions corresponded across modalities, while recognizing that methodological differences could contribute to differences in branching structure.

Behavioral clustering revealed a primary division between motor and non-motor components, mirroring the top-level split observed in the RSFC hierarchy. Within the non-motor branch, regions further subdivided into visual/auditory and higher-order components, including cingulate, retrosplenial, and parietal regions. In contrast, the RSFC hierarchy grouped retrosplenial cortex within the visual/auditory branch, separate from the higher-order branch containing cingulate cortex (**Fig. 3b**). The behavior-derived higher-order components further bifurcated into a parietal subdivision and a branch grouping the anterior M2/cingulate territory (**Fig. 2a-b**, “F” cluster) with the posterior retrosplenial territory (**Fig. 2a-b**, “Sp” cluster). These territories overlap regions associated with the mouse default mode network (DMN), whose subnetwork organization has been described in functional and structural connectivity studies^48,49^. Specifically, the grouping of anterior medial frontal and posterior midline territories resembles the broad anatomical organization of the DMN described in macaques^50^ and humans^51^. Together, these findings indicate that RSFC and stimulation-evoked behavioral maps share broad hierarchical divisions but differ in the arrangement of finer subdivisions.

#### Correspondence between RSFC and stimulation-evoked behaviors

The qualitative similarities between RSFC and behavioral topographies and hierarchies motivated a more quantitative comparison of their spatial boundaries. While clustering methods typically applied to RSFC and behavioral data yield hard classifications, these discrete assignments can obscure graded spatial variation and make estimated boundaries sensitive to the chosen thresholds or clustering parameters^52,53^. Hard classifications are sensitive to small variations in algorithmic parameters, which can lead to an overemphasis on the precise localization of boundaries. To address this limitation, our primary methodology focuses on continuous membership-strength scores describing each pixel’s affiliation with a cluster. Behavioral scores were obtained from HDBSCAN, whereas RSFC scores were derived from connectivity-profile similarity and rescaled between zero and one. We tested whether spatial transitions in cluster membership occurred at similar locations and followed similar orientations across modalities.

Soft clustering was performed for both RSFC and behavioral data, and “boundariness” (see methods) vector fields were computed for each pair of regions, such that the largest (*i.e.*, *L*^2^-norm) vectors orient normal to the boundary track (**Fig. S3a-c**). The boundariness vector field from both modalities were superimposed to qualitatively assess cross-modal boundariness congruity (**Fig. S3d**) derived from vector gradients. We assessed correspondence using cross-modal vector magnitude products (**Fig. 4b*iii***) and angles between unit-normalized vectors at each pixel (**Fig. 4b*iv***).

**Fig. 4.**
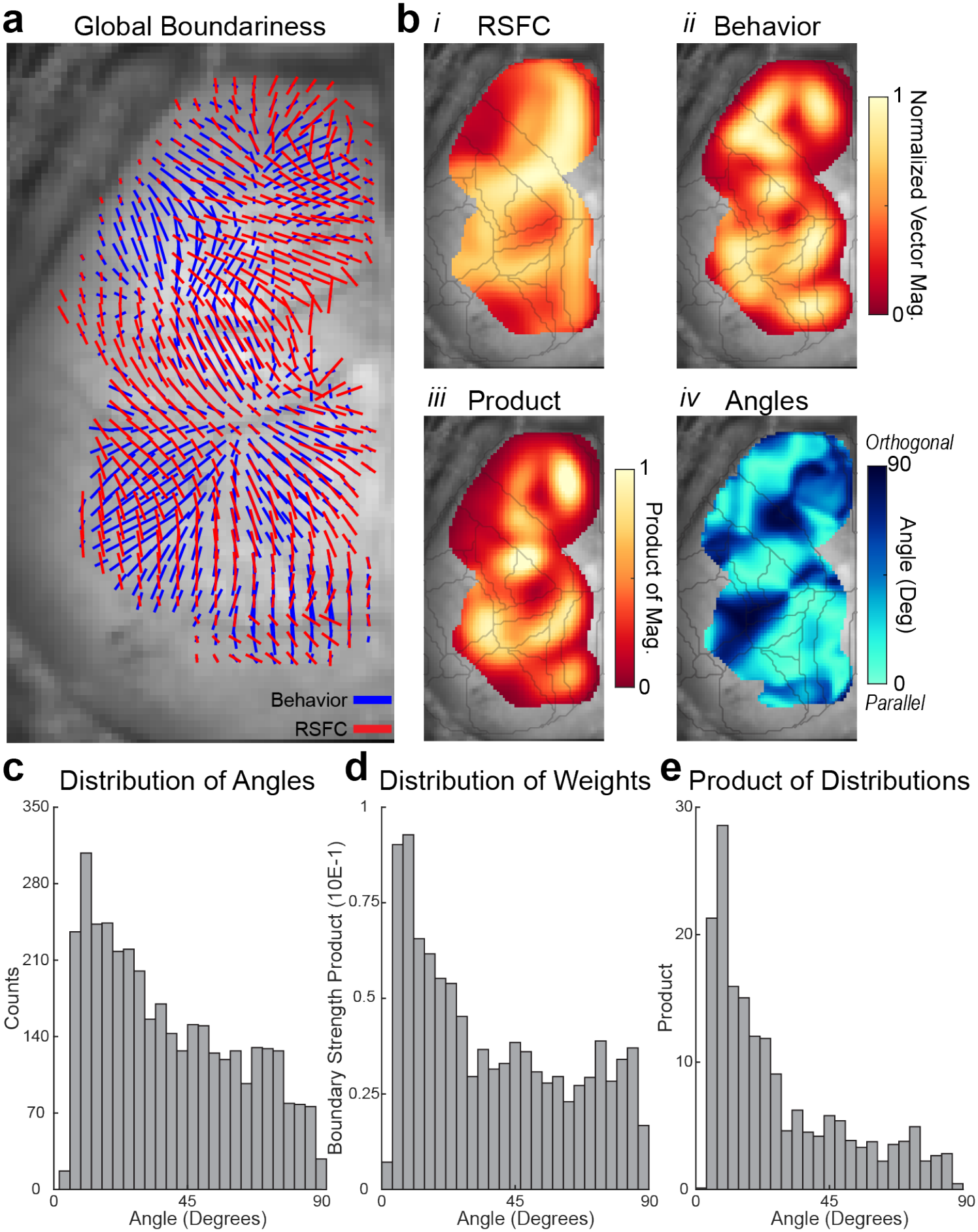
Correspondence between RSFC and behavioral boundaries. Soft clustering was applied to both RSFC and behavioral data, with ‘boundariness’ quantified for each pair of regions sharing a hard-classified boundary. Boundary maps that share borders were averaged to yield global boundariness measures. **a) Global vector boundariness**. The super-position of behavioral and RSFC global boundariness. **b) Topographic correspondence between modalities.** Vector magnitudes were computed for each pixel for both the RSFC and behavior global boundariness, then smoothed using a 5-pixel Gaussian filter and normalized to the maximum value. (i) RSFC boundaries were strongest extending from anterior medial regions to more central-lateral regions. Posteriorly, a boundary delineated the midline and encompassed the parietal region. (ii) For behavior, two main features were observed: a boundary encompassing the anterior part of the brain and a boundary encompassing the posterior part of the brain. (iii) The product of these scalar fields indicates where boundary strengths correspond between modalities. This product revealed correspondence between the parietal-encompassing border and a more posterior border. (iv) The angle between boundariness measures for both modalities was computed for each pixel and displayed on the cortical surface. A 0-degree angle indicates perfect correspondence (*i.e.*, parallel), while a 90-degree angle represents no (*i.e.*, orthogonal) correspondence. Significant correspondence between modalities was observed in the medial regions of the somatosensory and peripheral motor areas. Notably, strong correspondence was found throughout the retrosplenial area, as well as most of the parietal and secondary visual networks. In contrast, opposite correspondence was observed in the posterior parts of the somatosensory whisker-barrel and trunk regions, as well as M1/M2. **c-e) Overall correspondence of boundaries between modalities.** Panel (c) visualizes the distribution of angles, showing a broad range with a shift towards zero degrees. For each angle bin, the associated weight (RSFC-Behavior border product; see Fig. S3) was computed, and this distribution of weights is shown in panel (d), which reveals a narrow peak shifted towards 0 degrees. The product of these two histograms (e) indicates a significant shift towards 0 degrees, suggesting that boundary direction correspondence is most pronounced at large boundaries shared between modalities. Importantly, the null model for these distributions is represented by uniform distributions.

Vector angle analysis revealed strong cross-modal correspondence (*i.e.*, gradients were approximately parallel, and therefore, had small angles between modalities) in the peripheral/lateral regions of primary and secondary motor areas, somatosensory upper/lower limbs, retrosplenial, and parietal regions (**Fig. 4b*iv***). Little-to-no correspondence was found over two narrow swathes of the cortex: one covering central areas of primary and secondary motor regions and another over primary somatosensory barrel cortex and a posterior part of secondary motor. Moreover, vector magnitude products revealed strong boundaries shared by both maps around the parietal network (yellow ring in **Fig. 4b*iii***) and anteromedial networks. These locations correspond to regions of pronounced spatial change in RSFC reported previously^25^. These features were less apparent in the vector-angle map, indicating that boundary strength and orientation capture different aspects of cross-modal correspondence.

The distribution of angles across the cortex was concentrated around zero degrees, indicating preferentially parallel boundary orientations across modalities (**Fig. 4c**). Cross-modal boundary magnitude products, grouped by angle, were also concentrated around zero degrees (**Fig. 4d**), indicating that strong boundaries in both modalities tended to have similar orientations. Multiplying the two histograms further emphasized this concentration near zero degrees (**Fig. 4e**). In summary, this finding indicates that the correspondence of boundaries is more likely to occur at locations where both modalities have strong boundaries. Importantly, we note that the null model for these distributions would be a uniform distribution across angles, indicating no systematic relation between boundary orientation in the two modalities.

## DISCUSSION

### Summary of results

We found that boundaries between stimulation-evoked behavioral clusters corresponded substantially with boundaries defined by resting-state networks (RSNs) in the mouse cortex. The behavioral and RSN hierarchies shared a top-level motor/non-motor bifurcation but diverged at finer organizational levels, and alignment was strongest where both modalities exhibited prominent boundaries. This correspondence was robust across orofacial cortex, limb somatosensory cortex, retrosplenial cortex, and parietal regions. In contrast, the two modalities corresponded poorly in two narrow regions encompassing central motor cortex and somatosensory barrel cortex/posterior secondary motor cortex, which may reflect the limitations of our current behavioral measurements, as discussed below. Importantly, the behavioral clusters were derived by unsupervised clustering of motor outputs, with behavioral categories applied only after clustering. Altogether, these results connect stimulation-based motor mapping to intrinsic functional network organization without reference to predefined behavioral categories, enabling an approach for investigating cross-modal brain organization that is less biased by top-down experimental assumptions.

### Shared organization of behavioral and resting-state maps

#### Behavioral structure in spontaneous activity

Maps of behavior and RSNs largely agreed, particularly at the coarsest level of organization. This observation is consistent with prior studies linking stimulus-and task-evoked responses with spontaneous brain activity. In cat visual cortex, ongoing activity is organized into coherent spatiotemporal patterns^54^, some of which closely resemble the orientation maps evoked by visual stimuli^55^. In humans, RSNs similarly correspond to systems co-activated by tasks, both across large groups^27,56^ and within densely sampled individuals^31,57^. Whereas these studies relied on experimenter-selected stimuli or tasks, we find a similar correspondence for photo-elicited behaviors defined without prespecified categories, suggesting that it may reflect a more general feature of cortical organization. We consider three non-mutually exclusive explanations for this correspondence: co-activation of cortical regions during spontaneous behavior, shared anatomical connectivity and the activity propagation it supports, and coordination of cortical activity through arousal dynamics.

First, the similarity between behavior maps and RSNs may reflect the patterns of cortical activity surrounding behavior events. In awake mice, a small set of recurring spatiotemporal motifs accounts for most cortex-wide variance ^58^, movement and pupil dynamics (a proxy for arousal) explain a large fraction of widefield activity ^33^, and rapid fluctuations in zero-lag correlation can encode spontaneous behavior ^59^. At rest, sensory and secondary motor regions representing the same body part fluctuate together^25,26,60,61^ and are selectively recruited when that body part moves^8,21,62,63^ or its representation is stimulated^8,19,64^. RSFC may therefore partly reflect which regions are co-active during the animal’s own spontaneous movements and could explain why maps of photo-elicited behaviors resemble RSFC maps.

One possible explanation for the correspondence between RSFC and behavioral maps is Hebbian plasticity. Repeated coactivation during behavior may strengthen coupling among participating regions, contributing to correlated spontaneous activity at rest^65,66^. This account is consistent with the correspondence between resting-state networks and coactivation patterns across tasks^27,67^.

#### Anatomical connectivity and activity propagation

Second, the agreement between the two maps may reflect shared anatomical organization. However, neither map closely follows classical anatomical boundaries, consistent with extensive prior work in mice and humans. In mice, functional modules derived from spontaneous activity correspond only partially to cytoarchitectonic areas^25^, atlas-defined areas perform poorly as units for analyzing spontaneous activity^23^, and stimulation-defined motor maps extend beyond cytoarchitecturally defined somatomotor cortex^16^. Similarly, in humans, anatomically defined parcellations correspond poorly with the organization of spontaneous activity^31^ and with task-based functional boundaries^68^. Using spontaneous activity alone, Vanni *et al.*^25^ found that boundaries identified by clustering coincided with steep spatial gradients in RSFC. Our results extend this work by showing that RSN boundaries also align with transitions in the behaviors evoked by cortical stimulation.

Corticocortical connectivity may provide a stronger basis for the agreement between maps. Monosynaptic intracortical projections predict hemisphere-wide patterns of spontaneous and sensory-evoked activity^60^, and mouse RSFC between cortical areas closely reflects monosynaptic connectivity, although structural connectivity explains spontaneous correlations only in part^19,61,67^. Beyond cortex, reciprocal thalamocortical interactions support motor preparation^22^, while distinct descending cortical pathways contribute to different aspects of motor control^69^. Photostimulation may therefore engage the same distributed cortical–subcortical pathways that shape RSFC, providing a common structural basis for spontaneous activity and stimulation-defined motor maps

The spatial organization of these boundaries may also relate to patterns of propagating activity. Slow spontaneous activity in the 0.1-1 Hz band flows sequentially around a polymodal-association pinwheel^25^; spontaneous and sensory-evoked activity converge on a parietal association sink and a secondary anteromedial sink, and direct ChR2 activation reveals similar networks ^60^; and rotating waves centered on somatosensory cortex follow a circular axonal architecture mirrored in motor cortex^70^. Perturbation studies further support a causal role for propagation, showing that stimulating the source, but not the sink, of a conserved directional element of spontaneous activity recruits the full element^20,71^. At the infraslow frequencies examined here, spontaneous cortical activity exhibits structured temporal lags^72^. Such temporal organization raises the possibility that regions grouped together by RSFC participate in a common propagation motif. Stimulation at different sites within a territory may therefore recruit this motif, at least in part, and evoke comparable behaviors, whereas stimulation across its boundary may recruit a distinct motif and produce a different behavioral response.

#### Arousal as a shared organizing principle

Third, arousal may serve as a common organizing principle underlying both maps. In humans, ongoing arousal fluctuations are accompanied by global waves that propagate in parallel through neocortex, thalamus, striatum, and cerebellum, and these waves can account for topographically organized functional connectivity ^73^. In awake mice, cortex-wide calcium dynamics, including their propagation patterns, can be reconstructed from a time-delay embedding of pupil diameter, suggesting that spatially structured spontaneous fluctuations are in large part expressions of a low-dimensional process that coordinates brain and body ^32^. Furthermore, strongly functionally connected regions are co-activated at similar phases of globally propagating spontaneous waves, linking the spatiotemporal organization of activity motifs to functional connectivity^74^. From this perspective, RSNs comprise regions that occupy similar phases of an arousal-linked cycle, and boundaries between RSNs are regions where phase changes steeply. We speculate that territories where excitability fluctuates together across the arousal-linked cycle also have outputs that converge on a common motor program. Because arousal-related activity propagates throughout the brain^32,73^, the propagation motifs described above may themselves be partly expressions of arousal dynamics. Activity propagation and arousal may therefore not be fully separate explanations, but different views of the same underlying process. Our analyses establish spatial correspondence but do not distinguish among these proposed mechanisms or determine their relative contributions.

### Regional divergence between behavioral and resting-state maps

#### Limits of behavioral sampling

Limitations in behavioral recording and categorization may contribute to most of the regional divergence between the maps. The kinematic feature space was built from tracked limb features alone; whisker movements, quantitative orofacial kinematics, tail movements, breathing, blinking, pupil dynamics, and other physiological changes were not captured within our experimental set-up. The poor correspondence over barrel cortex may therefore reflect the omission of whisker-related responses from the feature space. Similarly, the "no tracked motor output" cluster residing within visual and parts of auditory cortex may include sites whose stimulation evoked effects we did not track. Across mammalian species, stimulation of somatosensory cortex evokes whisker retraction and limb and facial movements^64,75,76^, stimulation of posterior parietal cortex evokes complex multi-effector movements^77^, and microstimulation of V1 evokes saccades toward the stimulated receptive field in monkeys^78^. Stimulation of these sites may also have produced percepts without overt movement. For example, electrical stimulation of human visual and auditory cortex can elicit phosphenes and auditory hallucinations, respectively^79–81^, parietal stimulation can elicit the experience of movement in the absence of electromyographic activity^82^. Thus, absence of tracked motor output does not establish absence of a stimulation-evoked effect.

#### Different functional subdivisions and spatial scales

Non-correspondence between RSNs and motor maps formed contiguous bands, suggesting that the two maps may partition cortex according to different principles of functional organization. One interpretation is that the maps delineate cortex on different principles of functional organization. RSFC groups much of somatomotor cortex into a few broadly correlated systems ^23,25^. Although the dynamics and coarse parcellation of spontaneous activity vary with frequency^25,83^, static network topography is largely preserved from infraslow to higher frequency bands^26,72,83^. The behavioral readout, by contrast, subdivides the same territory according to which movements and body parts are recruited ^16,84–86^.

Within motor cortex, optogenetic stimulation of behavior and RSN mapping may identify different boundaries for different reasons. A behavioral boundary falls where the combination of limbs recruited by stimulation changes, whereas an RSFC boundary falls where the pattern of correlations changes. Because limb representations overlap extensively and their boundaries do not coincide^16^, the combination of recruited limbs can change within a single RSFC cluster, so behavioral boundaries need not coincide with, nor run parallel to, RSFC boundaries.

The level of hierarchical subdivision at which the maps are compared may contribute to this dissociation. The selected RSFC parcellation may group together territories that are separated in the behavioral map. Spontaneous activity carries effector-level structure, including somatotopically specific connections within human motor cortex^87^ and a body-part-specific topography in mouse secondary motor cortex^8,19,21,63,64,88^, part of a region included in one of the non-corresponding streaks. These findings raise the possibility that correspondence might improve when the broad RSFC clusters examined here are subdivided at finer levels of the hierarchy. A comparable situation exists in human cingulate cortex, where the anterior midcingulate is treated as a single region in regional parcellations, yet stimulation within it evokes different classes of complex action at different ventro-dorsal positions^89^, much as stimulation here evoked different behaviors within a single RSFC cluster. Comparing boundary alignment across multiple levels of subdivision in both maps would test whether their apparent dissociation depends on the level of the hierarchy being examined.

#### Cortical connectivity and descending output

Differences between the maps may also have a plausible anatomical basis. Both maps depend on connectivity that shapes shared cortical activity: direct corticocortical (intratelencephalic) projections and re-entrant cortico-thalamo-cortical and cortico-basal ganglia loops^47,90^. Evoked movement depends additionally on pyramidal tract output to brainstem and spinal cord, which does not return directly to cortex and receives largely unidirectional input from intratelencephalic neurons^91^. The basic topography of motor maps arises from segregated output projections^17^. Subcortical projections divide mouse motor cortex into multiple modules organized along two axes^92^, and corticospinal neurons in different motor regions terminate at different spinal locations^88,93^ and control different components of a reach-to-grasp movement^93^. A territory grouped into a single RSFC cluster can nevertheless contain several descending output channels serving different effectors. We propose that the contiguous bands of non-correspondence in motor cortex may mark such locations. Behavioral boundaries may more directly follow the organization of descending output, whereas RSFC boundaries may follow cortical and re-entrant connectivity. Co-registering maps of corticocortical and descending white-matter pathways with the behavioral and RSFC maps could help test whether behavioral boundaries within a shared RSFC territory coincide with changes in descending projection targets.

#### Boundary correspondence need not be exact

Shared organization does not require exact correspondence between RSFC and behavioral boundaries. Concurrent activation during a task does not necessarily imply correlation at rest, because task-evoked co-activation can reflect common input rather than intrinsic coupling^67^. In humans, whole-brain functional network architecture is highly similar across rest and dozens of task states, yet functional connectivity shifts slightly and consistently during tasks relative to rest^94^, and these shifts improve prediction of task-evoked activity^95^. By analogy, the streaks of non-correspondence between the RSFC and behavior maps may reflect genuine differences between the functional subdivisions of cortex defined by spontaneous activity and those defined by evoked behavior.

Critically, stimulation-evoked behaviors, like experimentally instructed tasks, are not necessarily “process-pure”^28^. A multi-limb action such as locomotion engages much of dorsal cortex, including motor, somatosensory, and association regions^96^, so its evoked activity is inherently transmodal. Tasks and RSNs therefore do not exhibit a one-to-one correspondence, as each task recruits portions of multiple RSNs without uniformly engaging all components of any single network^97^. Accordingly, we assessed correspondence at boundaries rather than between whole maps, since an evoked response spanning multiple networks, or only part of one, may still terminate at an RSFC boundary. Correspondence between evoked maps and intrinsic boundaries may therefore depend on how well a behavior isolates a single process. In a highly sampled human, an RSFC-derived areal parcellation corresponded with that individual’s task activations, though the quality of the correspondence depended on the task; more complex tasks tended to correspond less well. Thus, behavioral correspondence with RSFC boundaries may weaken as tasks become less process-specific^57^.

### Conclusion and Future Outlook

Our findings demonstrate substantial but incomplete correspondence between the cortical organization of optogenetically evoked behaviors and resting-state networks. Agreement across the broad motor/non-motor division and along prominent boundaries suggests that intrinsic activity and evoked behavior reflect shared principles of cortical organization. Regional divergence may reflect incomplete behavioral sampling or differences in the level of hierarchical subdivision at which the maps are compared. Other possible explanations include differences between the organization of intrinsic cortical interactions and descending motor output, and the recruitment of multiple networks by complex behaviors. Together, these results support a view in which spontaneous activity and stimulation-defined behavior provide complementary descriptions of distributed networks, with their correspondence potentially shaped by shared connectivity, ongoing brain state, and the organization of descending motor pathways. Given the substantial homology of functional architecture across mammalian species^98,99^, the observed correspondence may reflect general principles of mammalian brain organization.

Future work should distinguish these contributions by concurrently stimulating and recording spontaneous activity measurements in the same animals with more comprehensive behavioral and physiological monitoring, e.g., whisker, orofacial, and tail movements, as well as pupil diameter, breathing, and locomotion. More comprehensive tracking of these behavioral markers would help determine whether mismatches between spontaneous activity and generated behavior reflect unmeasured outputs or fundamental differences in mechanisms of functional organization. Comparing maps across spatial scales and arousal states would establish whether correspondence improves with finer network parcellations or varies with ongoing state. Finally, projection-specific recordings and perturbations could test whether regions within a shared resting-state network recruit distinct descending pathways, and whether stimulation within a behavioral territory engages a common pattern of activity propagation. These experiments would move beyond spatial correspondence to identify the circuit mechanisms linking intrinsic brain dynamics to coordinated behavior.

## METHODS

### Coordinated Movement Analysis and Spatial Clustering

Previously established^16^, photo-elicited movements of Thy1-ChR2 mice were analyzed using machine classification. In brief, nine Thy1-ChR2 mice were used for the experiments and underwent pan-hemispheric, optogenetic photostimulation (**Fig. 1a**). DeepLabCut feature tracking concurrently monitored and labelled photo-elicited movements of multiple limbs. Evoked movements were recorded using four cameras positioned around the animals, with all features triangulated into a 3D, co-registered space (**Fig. 1b)**.

Photo-elicited behaviors were classified using an in-house dimensionality reduction and spatial-clustering algorithm applied to a feature space defined by spatiotemporal, pairwise analysis of relative kinematics (SPARKi; Supplemental Methods Section 1-2; **Fig. S1, Fig. 2a**). This algorithm builds on principles from previously established methods^100,101^. Specifically, we employed Pairwise Controlled Manifold Approximation and Projection (PaCMAP^102^), a non-linear dimensionality reduction algorithm that learns a manifold structure and projects data into a lower-dimensional space (lower-dimensional embeddings) while aiming to preserve both local and global topological structure. The PaCMAP algorithm was selected over other nonlinear dimensionality reduction algorithms (*e.g.*, t-SNE, UMAP, *etc.*) owing to its low sensitivity to parameter selection while still preserving topological features^102^. Next, lower-dimensional embeddings were clustered using Hierarchical Density-Based Spatial Clustering of Applications with Noise (HDBSCAN^103^), which respects the intrinsic hierarchy (Supplemental Methods Section 3). This analysis provides an unsupervised, data-driven approach to estimating cortical representations of ethologically interpretable, multi-limb coordinated movements (**Fig. S2b**), which were also observed and classified by the human observers ^16^.

### Resting-State Functional Connectivity Clustering

Resting-state analysis was performed on previously published wide-field calcium imaging of 6, awake, Thy1-jRGECO1a mice^26^. In brief, each mouse contributed 30 minutes of resting-state data, which were filtered to retain frequencies over the infraslow activity band (ISA; 0.01 Hz - 0.08 Hz). For each mouse, calcium resting-state functional connectivity (RSFC) matrices were computed using all pixel-pairs^26,46,104,105^. Mouse RSFC matrices were averaged together to obtain group-level RSFC estimates, from which, resting-state networks (RSNs) were estimated using Ward’s hierarchical clustering method^106,107^, which, like HDBSCAN, respects the intrinsic spatial hierarchy (Supplemental Methods Section 3-4; **Fig. 3**).

### Membership Strengths

Both clustering methods (RSFC and behavior) yield hard classifications but obscure the underlying probabilistic nature of functional representations^108,109^. The boundary that emerges from hard classifications are sensitive to small changes in algorithmic parameters, leading to undue emphasis on precise localization of boundaries. Accordingly, our primary methodology utilizes probabilistic membership-scores (*i.e.*, a pixel’s likelihood of belonging to a particular cluster), which can be derived from hard classifications. To assess the correspondence of inter-modality cluster orientation, we compare membership gradients corresponding to behavior and RSFC.

To that end, HDBSCAN calculates pixel-wise membership strengths/scores (*i.e.*, likelihoods) for each hard-classified cluster (**Fig. S3a**). For RSFC, membership strength was computed by first calculating the spatial correlation between all pairs of seed-based FC maps to create a similarity matrix. Then, for each pixel within a hard-classified cluster, similarity maps were averaged and rescaled to lie between 0 and 1, resulting in cluster likelihood maps (**Fig. S3b**).

### Boundariness

For any pair of hard-classified, bordering regions within a given modality (*e.g.*, RSFC or behavior), “boundariness” was computed at each pixel. For a given modality, consider two likelihood maps (*u_n_* and *u_m_*) which share a hard-classified boundary. We define vector boundariness (as previously described^110^) between clusters *m* and *n* as:

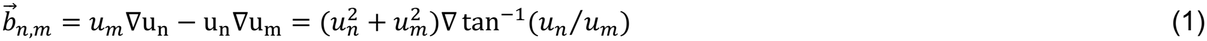

This measure reflects the boundariness ratio at any locus and is proportional to the sum of the squared likelihoods. Therefore, 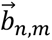 points in the direction of the boundary’s normal, with a magnitude that represents the strength of the boundary between the two regions (*i.e.*, how well-defined the separation of clusters is). As defined in equation 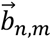 is a signed quantity, however, owing to the nature of vector boundariness, parallel and anti-parallel vectors are equivalent (*i.e.*, the separation between cluster *m* and *n*, with magnitude 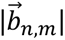, is equivalent to the separation between cluster *n* and *m*, also with magnitude 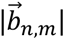).

Gradient fields of each likelihood map (∇*u*) are overlayed on likelihood maps (*u*) for visualization (**Fig. S3a-b**). Additionally, for all pairs of bordering regions, vector boundariness 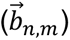, and algorithmically derived boundary loci/trajectories are displayed in Supplemental Methods Section 5-6, **Fig. S3a**.

To compute a global measure of vector boundariness across the cortex, we combined all the boundary-pair vector fields 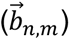. First, each boundary-pair’s vector field was decomposed into its magnitude and phase components, and phase was wrapped between zero and *π*/2. Next, to emphasize regions near the boundaries where the separation of clusters is most defined, we computed weights as:

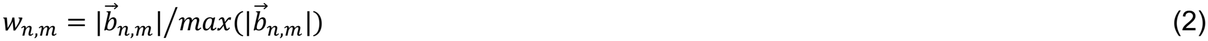

To ensure that each 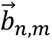 contribute equally to the global boundary measure, magnitudes were normalized by the total energy across all boundary pairs:

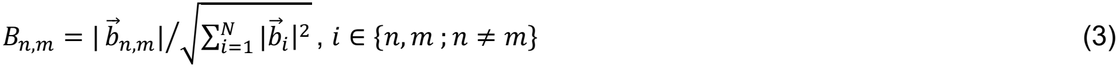

where *i* indexes a given boundary pair, and *N* is the set of all bordering region pairs.

Finally, the weighted averages of the phase and normalized magnitude values were computed to construct a single global boundariness vector field for both RSFC and behavior. This boundariness field is shown in **Fig. 4a** (as well as their constituents **Fig. S3d-e**).

### Boundary Correspondence

Our central hypothesis is that RSFC and behavior vector boundariness coincide and therefore yielded similar spatial orientations of network parcellations. We tested this hypothesis by computing the distribution of vector-boundariness-crossing angles. The RSFC and behavioral boundariness fields are superimposed in **Fig. 4a**. To better visualize the topography of angles, quivers are normalized to unit length in **Fig. S3e**. The alignment of these angles (*i.e.*, the angle between quivers) exhibited regional variation (**Fig. 4b*iv***). Importantly, if the RSFC and behavior vector boundariness fields are unrelated across the cortex, the angles between modalities should be uniformly distributed.

The analysis thus far opens the question of whether angle correspondence depends on the magnitude of vector boundariness. Therefore, the product of vector boundariness magnitudes was computed as:

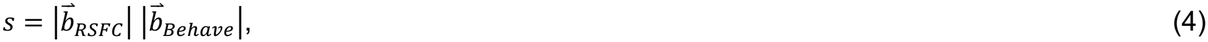

and illustrated in **Fig. 4b*iii***. The product *s* reflects the boundary strength correspondence in both modalities. We computed *s* for each angle bin (**Fig. 4c**) and weighted the angle distribution by *s* (**Fig. 4d-e**), thereby revealing which inter-modal angles are more frequent in regions with shared strong boundariness in both RSFC and behavior.

---

**Fig. S1.**
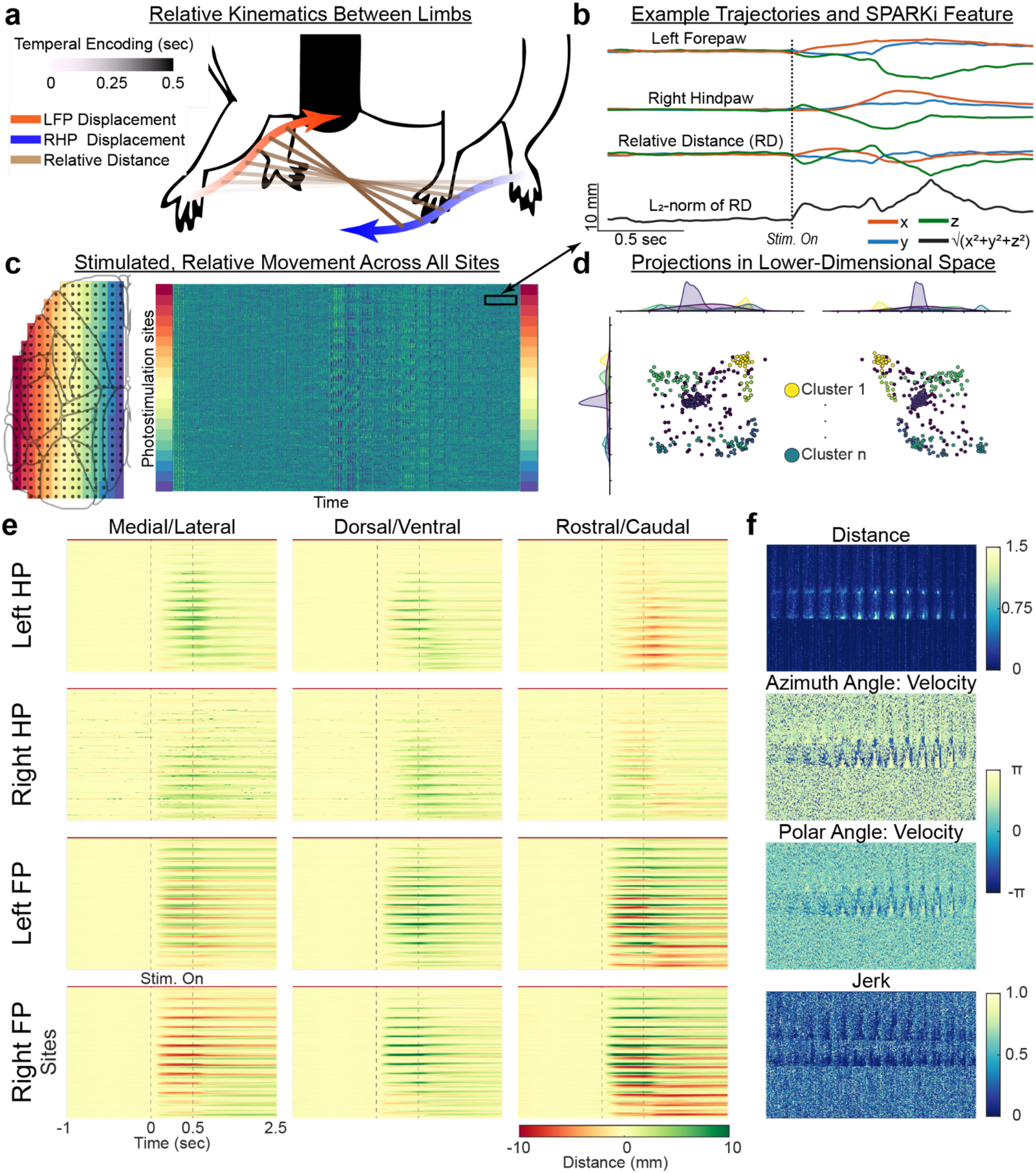
Group-averaged 3D stimulation site dynamics and SPARKi-based classification of photo-elicited behaviors. a) Spatiotemporal, pairwise analysis of relative kinematics. Pairwise kinematic relations (*e.g*., left forepaw and right hindpaw) were calculated from group-averaged 3D trajectories for all six limb pairs at every timepoint and stimulation site. This produced spatiotemporal, pairwise analysis of relative kinematics (SPARKi) features. The cartoon illustrates left forepaw (LFP) and right hindpaw (RHP) displacement and the relative distance between them; shading indicates time from stimulus onset (0–0.5 s). **b) Example trajectories and SPARKi features.** Example x-, y-, and z-trajectories of the left forepaw and right hindpaw are shown, along with their relative distance (RD) and the L₂-norm of RD. SPARKi features comprised time series of relative distance, velocity, acceleration, curvature, and torsion, together with the azimuthal and polar angles of velocity and acceleration (nine features in total). **c) Stimulated relative movement across all sites.** SPARKi features were smoothed with a Gaussian filter, downsampled to 10 Hz, and z-scored. They were then concatenated into a 2D spatiotemporal matrix of 378 stimulation sites (rows) by 1,350 temporal samples (columns: 25 time points × 6 limb pairs × 9 features). **d) Projections in lower-dimensional space.** Photo-elicited, multi-limb coordinated movements were classified with an in-house algorithm. PaCMAP was used for non-linear dimensionality reduction. The lower-dimensional embeddings were then clustered with HDBSCAN, which preserves the hierarchical structure of the data. Points are colored by cluster assignment, and marginal distributions are shown along each axis. **e) Group-averaged 3D site dynamics.** Displacement of the left and right hindpaws (HP) and forepaws (FP) is shown along the three directions for every stimulation site (rows). Stimulation lasted 500 ms, between the black dotted lines. **f) Example SPARKi features for all sites.** Shown are relative distance, the azimuthal and polar angles of velocity, and jerk.

**Fig. S2.**
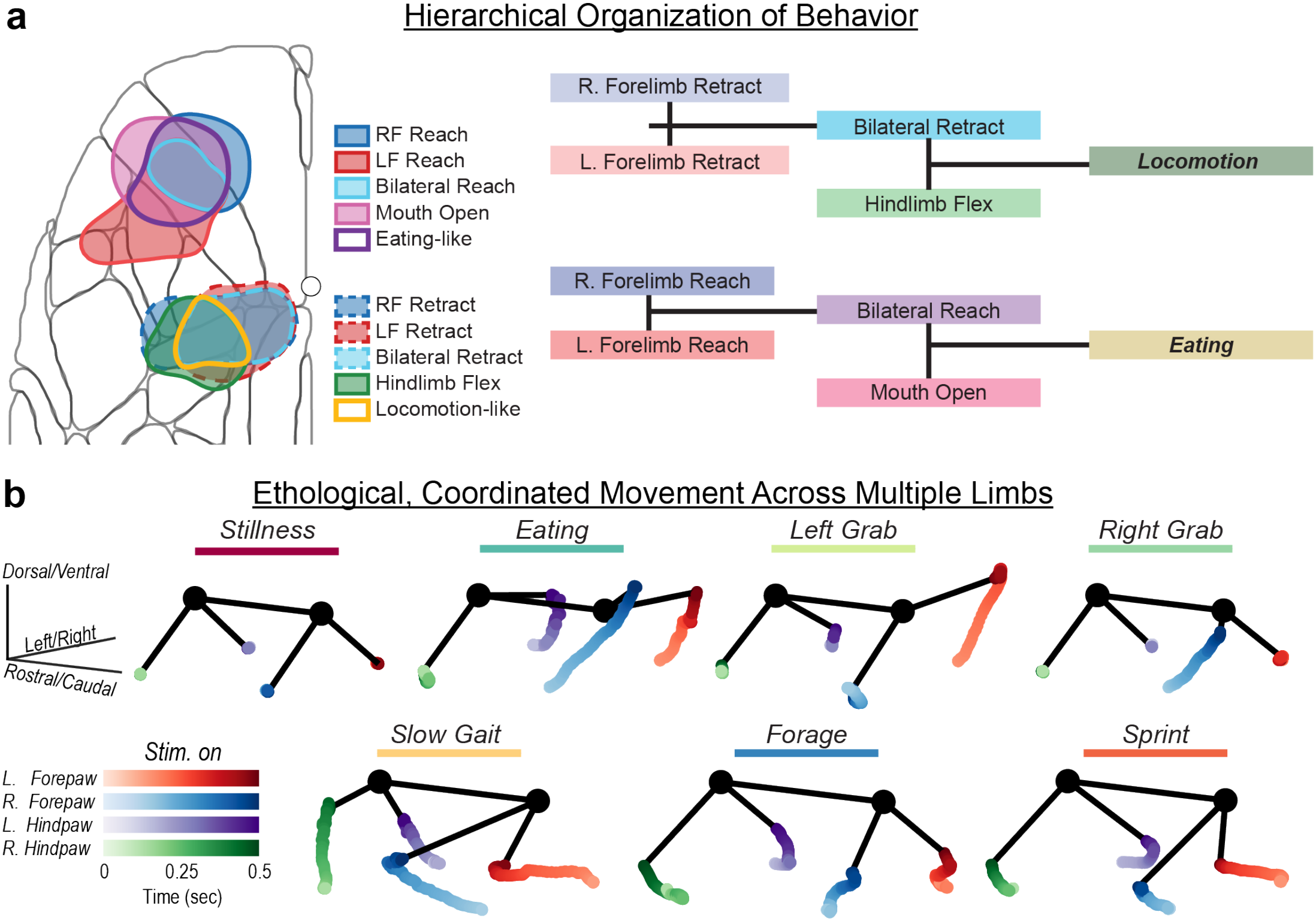
Photo-elicited multi-limb movements are hierarchically organized and reflect ethologically interpretable behaviors. **a) Hierarchical organization of behavior.** Left: cortical regions eliciting limb movements are overlaid on the dorsal cortex. Anterior regions (solid outlines) elicited right-forelimb (RF), left-forelimb (LF), and bilateral reaching, mouth opening, and eating-like movements. Posterior regions (dashed outlines) elicited RF, LF, and bilateral retraction, hindlimb flexion, and locomotion-like movements. Right: these component movements combine hierarchically into coordinated behaviors. Unilateral forelimb reaches combine into a bilateral reach, which, together with mouth opening, yields eating. Likewise, unilateral forelimb retractions combine into a bilateral retraction, which, together with hindlimb flexion, yields locomotion. **b) Ethological, coordinated movement across multiple limbs.** For each behavior cluster identified by the automated classification algorithm (Fig. S1; Fig. 2a), the 3D trajectories of all four paws were averaged across the cluster’s stimulation sites. These averages are shown in a common dorsal/ventral, left/right, and rostral/caudal reference frame. Clusters include stillness (no tracked movement; 0), eating (E), left grab (LG), right grab (RG), slow gait (SG), foraging (F), and sprinting (Sp). They range from unilateral forelimb actions to rhythmic, sequential movements of all four limbs, consistent with locomotion at different speeds. Each paw has its own color (left forepaw, red; right forepaw, blue; left hindpaw, purple; right hindpaw, green). Lighter shades mark times near stimulus onset and darker shades mark the end of the 0.5-s stimulus.

**Fig. S3.**
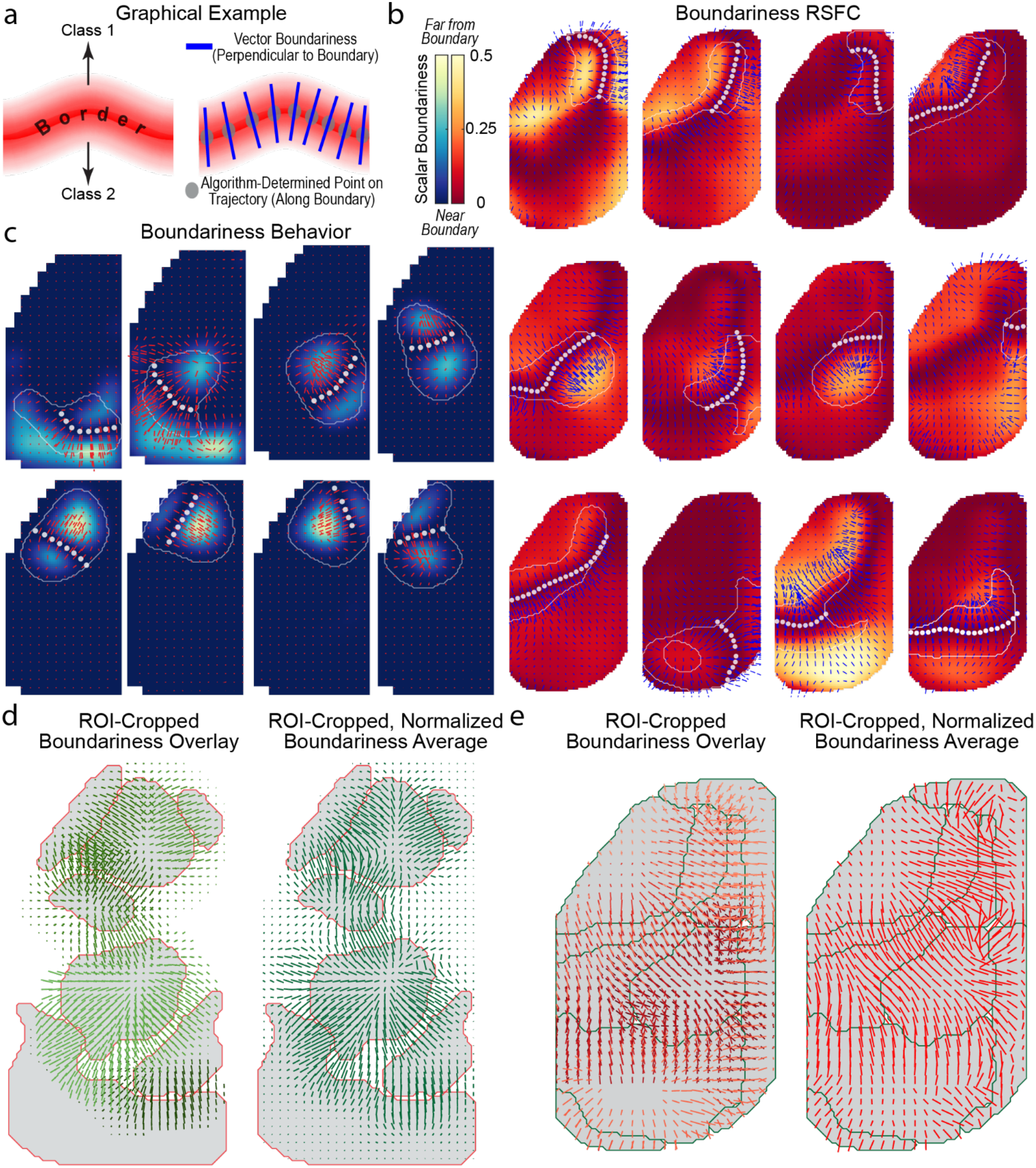
Quantification of boundariness for function and behavior. **a) Simplified cartoon of algorithmic determination of boundariness.** Scalar boundariness – defined as *f* = (1⁄2)(*u*_1_ − *u*_2_)^2^ such that *u_n_* is a membership score/likelihood map for the *n_t_*_ℎ_ cluster – was computed for all regions that shared a hard-classified boundary. For instance, for classes 1 and 2, which are located on top of one another, a redder region indicates where pixels have equal probability of belonging to class 1 and class 2 (an approximately 0 scalar boundariness; *u*_1_ = *u*_2_). Vector boundariness – defined as 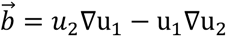 such that ∇ is the gradient – is computed for each pixel and, by construction, points orthogonal to the boundary defined as the 0-contour of *f*. Additionally, points along the boundary are computed using an algorithmic, iterative approach. **b-c) Data-driven boundaries for RSFC and behavior.** For all region-pairs sharing a hard-classified boundary, vector and scalar boundariness were computed and visualized. Vector-magnitude was computed and a contour line delineating the top 25th percentile was drawn. Loci on the boundary were constrained to this region-of-interest (ROI) and were derived and visualized. Boundary tracks (indicated by white dots) clearly delineated scalar boundariness. Furthermore, vector boundariness was largest near the tracks and pointed orthogonal to the track. **d-e) Combining all boundary-pair boundariness into global boundariness**. For each boundary map (panels b-c), vector fields were constrained to their ROIs and overlaid (left panel). For pixels that had multiple vectors, a weighted average was performed. Before vector averaging, many vectors pointed parallel; however, in many regions, this was not the case (*e.g*., behavior between LG and RG and RSFC between parietal and anterior regions). These cases where vectors were not parallel occurred in regions that shared borders with many regions. For purposes of visualization, all 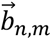 were cropped (white ROI-line outlining 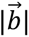 > 75th percentile) and superimposed.

## Notes

### Competing Interest Statement

The authors have declared no competing interest.

