## Supplemental for "Cortical Organization of Evoked Behavior Reflects Intrinsic Network Architecture"

### METHODS

#### *1. Spatiotemporal Kinematics and Pre-processing*

The algorithm was performed on group-averaged 3D trajectories (*i.e.*, left/right- for- and hind-paws). Spatial kinematic relations were calculated for every pairwise limb comparisons (*e.g.*, left forepaw and right hindpaw) at each timepoint and stimulation site, resulting in spatiotemporal, pairwise analysis of relative kinematics (SPARKi) features (**Fig. S1**). Specifically, this analysis consisted of kinematic vectors of relative distance, velocity, acceleration, curvature, and torsion (**Fig. S1a,e-f**). Vectors at each time point were compressed to scalars using a Euclidian norm to simplify the interpretation of this 3D data. Moreover, the angles (Azimuthal and Polar) of velocity and acceleration were calculated. Consequently, we derived 9 spatiotemporal features for every pairwise comparison and timepoint.

To further refine these metrics, a Gaussian moving filter was applied ($\sigma = 3$, or a full-width-at-half max $= 2\sigma\sqrt{2\ln(2)} \cong 2.35\sigma$, which is ~1.5% of the peri-stimulus block) and data were down sampled to 10 Hz using an anti-aliasing algorithm (MATLAB 2022, resample). After temporal Z-scoring, data was consolidated from a 3D (time, pairs of limbs, and SPARKi features) matrix into a 2D mass spatiotemporal matrix with dimensions 378 sites by 1350 temporal samples (derived from the concatenation of 2.5 seconds at 10 Hz or 25 time points, 6 pairwise comparisons, and 9 SPARKi features).

#### *2. Classification Algorithm: Optimization, Performance, and Visualization*

A tailored grid search was performed to maximize the density-based clustering validation index (HDBSCAN internal function ‘validity_index’, or DBCVI), which is bounded by -1 (worst) and 1 (best) and is a measure of cluster distinctness [1]. This index/score was chosen over more conventional clustering scores (*e.g.*, Dunn index and Silhouette Score) that implement cohesion/dispersion and separation, as their interpretation relies on the assumption that clusters are hyper-spheroidal.

PaCMAP is known to be robust to variable parameter selection [2, 3]. Nevertheless, in the 2D mass spatiotemporal matrix, local variations occupy narrow sections, with the dynamics of a single limb pair only covering about twenty-five samples, or around 2% of the matrix's total width. To address this, we varied PaCMAP's number of neighbors from 10 (more local) to 25 (more global) and adjusted the further-pair-to-number-of-neighbors ratio (FP_ratio in Python’s PaCMAP), which helps balance local versus global feature preservation, from 0.5 (more local) to 2 (more global) in 0.25 intervals. These parameters were chosen to further preserve local features. Additionally, the number of components was explored in the range of 25-150 in increments of 25.

For clustering of the PaCMAP embeddings, HBDSCAN minimum cluster size was swept from 5-10 (1.5% to 3% of total number of stimulations sites) over intervals of 5, and the minimum number of samples to be considered a core-point of 3, 5, and 10. The cluster selection method was tested between the Excess of Mass method (HBDSCAN’s cluster_selection_method=’eom’, which works by identifying where the most mass is located in the dendrogram) and the leaf method (which considers each leaf of the dendrogram as a separate cluster). Optimal parameters were constrained to yield 6 or more clusters, which was chosen owing to the number of clusters observed by user annotation [4].

As one measure of algorithm performance, HBDSCAN labels a probability (likelihood) of each site assignment as a measure of confidence of correct label assignment, which is displayed across the cortex (**Fig. S5**). Additionally, the validity index was used to assess clustering performance.

Cluster assignments for the identified clusters of each photo-stimulus site determined by our algorithm were mapped onto the cortex. For visualization, a Gaussian spatial filter of $\sigma = 4$ pixels were applied to the map which was contoured to yield a behavior map with hard boundaries (**Fig 2a**). Contiguous clusters with less than 10 pixels (<0.061% of the total field of view) and clusters that HBDSCAN deemed noise were excluded from the final map. For each cluster, all pixels within the cluster were averaged and the temporal dynamics of multi-limb motion were visualized (**Fig. S2b**).

#### *3. RSFC Clustering*

Ward’s method was implemented to assess RSFC hierarchy. This method was selected owing to its relative insensitivity to outliers compared to other linkage methods and is well suited for data with varying cluster sizes and shapes. This method has been previously applied to RSFC data in humans [5-7] and has been demonstrated to be a robust clustering method [7]. Each hard-classified region was binarized (within- and outside- region) and smoothed with a 1.5-pixel Gaussian filter and thresholded above 0.5 (**Fig. 3a**).

#### *4. Hierarchal Structure*

Both behavior and RSFC clustering techniques were chosen to preserve hierarchy. Condensed trees (**Fig. 2b, 3b**) provide a visualization of the hierarchical structure of clustering. In this tree, each branch symbolizes a potential cluster. Moving from the bottom to the top of the tree (corresponding to decreasing densities for HBDSCAN, and increased variance when merging for Ward’s method), thresholds for defining a cluster become less stringent. When branches merge, it signifies that two clusters have combined into one at less stringent criterion thresholds. A branch that remains separate for a longer vertical stretch indicates a more persistent and stable cluster across different thresholds. HDBSCAN utilizes this tree to identify ‘final’ clusters, which are indicated by non-black colors (**Fig. 2b**).

The RSFC clustering using Ward’s method was displayed at a hierarchical level corresponding to previously established RSFC topography [8-10] (**Fig. 3b**). To evaluate correspondence of cross-modal hierarchy, a clustering threshold was chosen that most closely aligns with previous data-driven clustering [8] (threshold of ~815, resulting in 12 clusters). For the purposes of determining cross-modal boundary correspondence, the threshold was chosen to be a slightly more granular resolution (threshold of ~1,052, resulting in 8 clusters).

#### *5. Boundary Trajectories*

To find all loci along the boundary between a pair of hard-classified, bordering regions, an in-house algorithm was derived. First, consider:

$f = (1/2)(u_1 - u_2)^2$ (1. Scaler boundariness)

$\nabla f = (u_1 - u_2)\nabla(u_1 - u_2) = \vec{g}$ (2. Gradient of scalar boundariness; orthogonal to boundary)

$\vec{b}_{norm} = \vec{b}/\,|\vec{b}|$ (3. Unit-norm vector boundariness)

A boundary is therefore defined a boundary where scalar boundariness (1) is a minimum and vector boundariness (2) is maximum and points orthogonal to the boundary (see **Fig. S3a** for simplified, graphical example). Algorithmically, the boundary trajectory/loci can be derived through marching parallel to the boundary. That is, let $\vec{d}$ be a small displacement of length $\varepsilon$ along the approximately zero-value contour, *i.e.,* parallel (tangent) to the boundary (track):

$$\vec{d} = \frac{\varepsilon}{\sqrt{g_x^2 + g_y^2}} \begin{bmatrix} g_y \\ -g_x \end{bmatrix}.$$

We note that $\vec{g} \cdot \vec{d} = 0$; $|\vec{d}| = \varepsilon$.

Our algorithm consists of steps:

1. Let $\vec{p}$ denote points on boundary ($f \approx 0$). Start at a point on the boundary, $\vec{p}_0$, where $f \approx 0$ (*i.e.*, the minimum of the f-image, constrained to bordering regions)
2. Advance track by $\vec{d}$ (move to new point $\vec{p}_0 + \vec{d} = \vec{p}_1$). The new value of $f$ will be close to but not identically $0$ owing to the constraints of the grid. Compute $\nabla f = \vec{g}$ evaluated at $\vec{p}_0 + \vec{d} = \vec{p}_0$.
3. Correct the track point by moving to point $\vec{p}_1 + q\vec{b}_{norm}$ where $q$ is determined by parabolic interpolation of $f$ sampled at ($\vec{p}_1 + n\epsilon_2\vec{b}_{norm}, \ldots\ \vec{p}_1 \ldots,\ \vec{p}_1 + n\epsilon_2\vec{b}_{norm}$), such that $n$ ranges from $[-\frac{2\epsilon}{\epsilon_2}, \frac{2\epsilon}{\epsilon_2}]$. The value of $q$ is computed by parabolic interpolation at the minimum sampled point and its neighbors.
4. Continue tracking (return to step 2) until the end point is reached.

5. Return to $\vec{p}_0$ and track in reverse direction along the boundary (move to point $\vec{p}_0 - \vec{d} = \vec{p}_1$).
6. Continue until failed reaching image edge.

Examples of likelihood maps and their gradients (**Fig. 2c, 3c**), scaler and vector boundariness, and boundary trajectories are visualized for both behavior (**Fig. S3c**) and RSFC clustering (**Fig. S3b**). For behavior, $\epsilon_2 = 4$ and $\epsilon = 2$; for RSFC $\epsilon_2 = 3$ and $\epsilon = 0.5$.

##### *6. Overlapping Boundariness Across Boundary-Pairs*

For visualization, all boundariness maps for a given modality were cropped and superimposed. Specifically, pixel-wise vector magnitude (*i.e.*, $|\vec{b}|$) was computed and binarized to retain the top $25^{th}$ percentile, thereby creating a region of interest (ROI). This ROI mask was smoothed with a 5-pixel Gaussian kernel and thresholded at 0.5 (**Fig. S3b-c**, white contour lines). The vector fields, cropped by their top 25% ROIs, were then superimposed (**Fig. S3d**, left; **Fig. S3e**, left). Note that some pixels contain multiple vectors, indicating regions where the ROIs overlapped.

#### RESULTS

##### *1. A Robust Coordinated Movement Classification Algorithm*

The grid search minimizing the density-based validity index yielded the number of components as 25, the number of neighbors of 15, the FP_ratio of 0.5, the minimum cluster size of 10, and a minimum number of samples of 3. Our behavior classification algorithm performed well, with a density-based clustering index of 0.37. HBDSCAN probabilities across the cortex were exceptional (0.96 [0.56, 1.00]).

##### *2. Soft Clustering*

Soft clustering was applied to both behavioral data (**Fig. 2c**) and RSFC clustering algorithms (**Fig. 3c**). For each clustering method, the resulting clusters were accompanied by a likelihood/membership map that indicates the probability of each pixel belonging to that cluster. Generally, the behavior membership maps showed much greater focality and higher likelihood.

##### *3. RSFC and Behavior Boundariness*

For both behavior and RSFC, 'boundariness' was quantified for each pair of regions sharing a hard-classified boundary (**Fig. S3**). All cluster-pair vector boundariness was aggregated to provide a global assessment. Each cluster-pair vector field was masked to include only vectors within the top 25% of magnitudes, and masked fields were overlaid before and after averaging. For behavior, few sites had multiple vectors (**Fig. S3d**, left), indicating spatial sparsity and distinct clusters. In RSFC, (**Fig. S3e**, left) many sites had multiple vectors, highlighting regions with numerous bordering areas.

Global vector boundariness measures were compressed to vector magnitude (as described in [12]) to identify strong boundaries for both RSFC (**Fig. 4b*i***) and behavior (**Fig. 4b*ii***) and were multiplied to assess boundary-magnitude correspondence between modalities (**Fig. 4b*iii***). Resting-state boundary magnitudes (**Fig. 4b*i***) revealed a prominent border extending from the anterior-medial to the center-lateral regions, effectively separating the motor and anterior somatosensory areas. Additionally, RSFC boundary magnitudes identified a track encompassing the parietal and anterior-medial somatosensory regions, as well as a boundary that distinguished the retrosplenial area from more lateral regions. Behavior boundary magnitude (**Fig. 4b*ii***) revealed a large boundary that bifurcated secondary motor and a boundary that split primary and second motor. Additionally, a boundary encompassed parietal and anterior-medial somatosensory, encompassing which was similar in RSFC boundary magnitude. As a result, the product of boundary magnitudes (**Fig. 4b*iii***) exhibited dominant two boundaries engulfing a region in the primary motor and anterior-medial regions.
